# Functional connectivity, not receptor architecture, tracks individual and cocaine-related variation in intrinsic neural timescales in macaques

**DOI:** 10.64898/2026.12.18.775279

**Authors:** Tait Erickson, Cyrus Ghane, Jan Zimmermann, Ana M.G. Manea

## Abstract

Intrinsic neural timescales (INTs) lengthen along the cortical hierarchy and are usually treated as a fixed property of each area, yet they differ between individuals and change with brain state. Which properties of the cortex account for the shared hierarchy, for individual differences and for change within individuals is unknown. We measured INTs and functional connectivity (FC) with ultrahigh-field resting-state fMRI in 16 drug-naive macaques and related both to a normative reference map of receptor architecture in macaque cortex. We then followed three further macaques from a drug-free baseline through three months of cocaine self-administration. In naive macaques, receptor architecture and FC explained distinct portions of the variance in INTs. Receptor architecture aligned with the layout shared across individuals, whereas FC captured what was individual. Each macaque’s INT map followed its own FC map and not those of other macaques. During cocaine self-administration, INTs were shorter across sensory, parietal and default-mode cortex from the first week onwards. The decrease was largest in regions that lost functional connections and smallest in regions that gained them, whereas receptor architecture, overall or for any of the 14 receptor types, did not predict where INTs changed. Intrinsic timescales thus combine a shared layout that aligns with receptor architecture with an individual component that follows FC and shifts as FC changes.

## Introduction

Neural activity unfolds over multiple timescales that differ systematically across the cortex. Spontaneous activity in sensory areas decorrelates quickly, whereas activity in association areas persists for longer, and this progression follows the anatomical hierarchy^1^. This hierarchy has been observed across recording methods and species, in single neurons of mice, macaques and humans^1,2^, in neuronal populations of the mouse cortex^3,4^, in human intracranial recordings, magnetoencephalography (MEG) and fMRI^5–11^, and in macaque fMRI^12^. Intrinsic neural timescales (INTs) have therefore been proposed as an organizing principle of cortical processing, with short timescales supporting the tracking of rapidly changing input, and long timescales the integration of information over time^12,13^.

What sets these timescales has usually been studied in terms of the fixed architecture of the brain^14,15^. In large-scale computational models, the hierarchy arises from a gradient of local recurrent excitation combined with connectivity between areas^16,17^. Empirically, timescales covary with cortical myelination and with the expression of genes for synaptic receptors and ion channels^8^. Moreover, in humans, timescales follow structural connectivity^18^, the embedding of regions in structural and functional networks^19^, and changes in functional connectivity (FC) between rest and task^9^, and in macaques they follow the gradients of FC^12^. Yet timescales are not constant. They differ between age groups^8^ and change with attention, task demands and behavioral context^8,20,21^. They are also altered in psychopathology^7,22,23^. A property that is anchored in the anatomical hierarchy, and yet varies between individuals and states, likely has more than one source.

One candidate that has not been tested directly is the density of neurotransmitter receptors. Receptors are a plausible contributing factor, given that the time over which a synaptic input acts depends on the receptors that mediate it. Persistent activity depends on NMDA receptors both in recurrent network models^24^ and in the macaque prefrontal cortex^25^. Activity is also modulated by dopamine D1 receptors, whose density per neuron increases along the cortical hierarchy^26^. More generally, the regional molecular composition related to synaptic transmission has been proposed to underlie the selectivity of cortical areas for different timescales^14^. An area with a higher receptor density (RD) could therefore sustain activity for longer. So far, however, the evidence for this is indirect. In humans, timescales follow the expression of genes for receptor subunits and ion channels^8^, but gene expression measures mRNA rather than receptor proteins. Receptor densities estimated with positron emission tomography (PET) have been related to the spectral power and temporal autocorrelation of MEG signals in multivariate models^27–29^, and to the difference in timescales between patients and controls^23^. In the macaque, the densities of 14 receptor types per neuron have been measured by autoradiography and increase from sensory to association areas^30^, but to our knowledge they have not been compared with timescales. The relationship between timescales and FC, by contrast, is well established, but it has mostly been examined in group-average maps, at the level of connectivity gradients or regional connectivity strength. Averaging retains only the layout that individuals share, so it can reveal predictors of that layout but not of how individuals diverge from it. This matters for FC, because it differs between individuals and changes with state^9,31,32^ and could therefore account for the part of timescales that varies. Testing this requires measuring timescales and FC in the same individuals. A receptor map that is common to all individuals can then account only for the layout they share, which leaves FC to explain how individuals differ.

To our knowledge, most of the neural timescale findings come from cross-sectional data or maps acquired at a single point in time. Given that many cortical properties covary along the hierarchy, a natural extension of this work is to ask which of them tracks timescales as timescales change. This can be done by perturbing the brain and following the same individuals over time. Chronic cocaine self-administration is well suited to this. Cocaine blocks the dopamine, noradrenaline and serotonin transporters, raising synaptic monoamine levels that act on several of the mapped receptors, including D1, α2, 5-HT1A and 5-HT2A^33–35^. Chronic exposure also alters receptor availability. In rhesus macaques, striatal dopamine D1 receptor densities change after extended cocaine self-administration^36,37^. Chronic cocaine use is also associated with altered FC^38–40^. It therefore engages both candidate predictors.

Here, we measured intrinsic timescales and FC with ultrahigh-field resting-state fMRI in 16 macaques (non-human primates, NHPs) and related both measures to existing RD maps of the macaque cortex^30^. We asked whether, and to what extent, the hierarchy of timescales follows the hierarchy of RD, and whether RD and FC explain the same or different parts of the variation in timescales. We then followed three macaques from a drug-free baseline through three months of cocaine self-administration^40^ and asked whether the RD hierarchy or changes in FC predict where timescales change. Because RD varies along the hierarchy^30^, a perturbation acting through receptors would not be expected to affect all regions equally. If the effect of cocaine depends on the local receptor architecture, the change in timescales should differ between the levels of this hierarchy, similar to the hierarchy-dependent alteration of timescales reported in psychosis^22^. Alternatively, timescales may change where an NHP’s FC changes, irrespective of RD. The two accounts are not mutually exclusive.

In drug-naive NHPs, timescales and RD followed similar hierarchies. RD and FC explained distinct portions of the variation in timescales. RD aligned with the shared timescale layout, whereas connectivity captured the timescale map of the individual NHP. During cocaine self-administration, timescales shortened across sensory, parietal and default-mode cortex. The RD map did not predict which regions changed most. Instead, timescales shortened most in regions that lost functional connections and least in regions that gained them. Intrinsic timescale organization thus combines a layout shared across NHPs that aligns with RD with an individual component that follows each NHP’s FC and shifts as FC changes.

## Results

### Receptor density and functional connectivity explain distinct components of intrinsic neural timescales (INTs)

INTs were estimated from resting-state fMRI in 16 NHPs and averaged within 45 cortical regions of interest (ROIs) (see **Methods**). In line with previous results^1,12^, INTs were shortest in visual cortex and longest in association cortex (**Fig. 1a**). This hierarchy was shared across NHPs. The regional INT profiles of two random halves of the group were strongly correlated (median r = 0.72 across 1,000 random splits).

**Figure 1.**
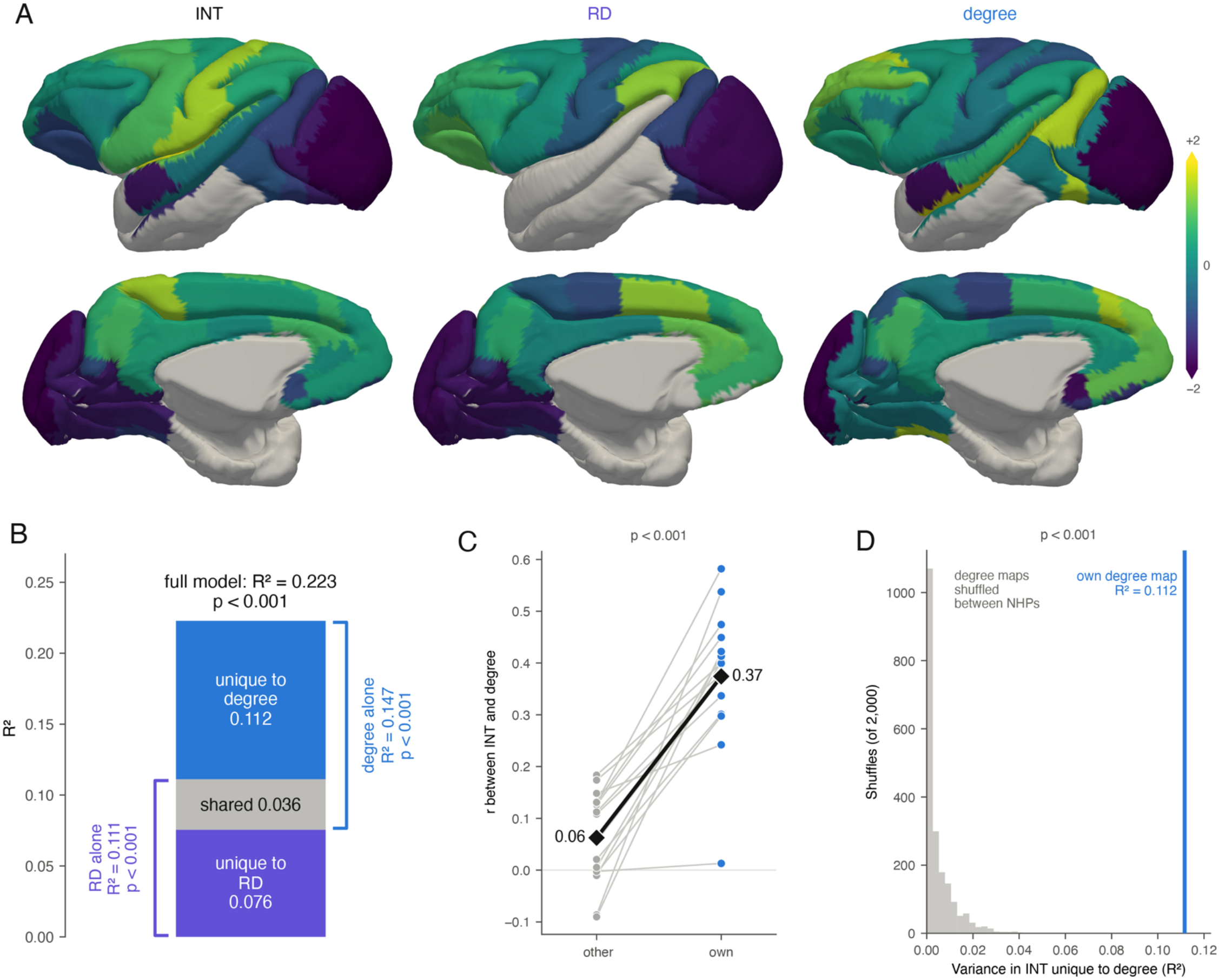
The relationship between receptor density, functional connectivity and intrinsic neural timescales. **(a)** Group-level maps of intrinsic neural timescales (INT, n = 16 NHPs; 45 ROIs), receptor density (RD, PC1 of 14 receptor maps^30^; 29 ROIs) and functional connectivity (degree, n = 16 NHPs; 45 ROIs). Color scale: z-score across ROIs (±2 SD). **(b)** Variance in regional INT explained by RD and degree (n = 16 NHPs; 29 ROIs). Values were rank-transformed and z-scored across ROIs within each NHP, then pooled across NHPs. All terms were significant against spatial surrogates of each NHP’s INT map (p < 0.001). **(c)** INTs follow each NHP’s own degree map. Own-map correlations were higher than other-map correlations in all NHPs, and their mean exceeded that of all 10,000 random reassignments of degree maps to NHPs (p < 0.001). Grey circle: mean Spearman r (n = 15 INT-other degree pairings). Blue circle: Spearman r, individual INT-degree. Black diamonds: mean Spearman r (n = 16 NHPs). **(d)** Variance in INT uniquely explained by degree depends on each NHP’s own degree map. The unique variance obtained with individual INT-degree maps (R² = 0.112) exceeded that of all 2,000 random reassignments of degree maps to other NHPs (mean R² = 0.005, p < 0.001). Blue line: individual INT-degree maps. Grey histogram: reassigned degree maps.

We first asked whether, and to what extent, INTs follow the hierarchy of RD. As a measure of RD, we used an existing dataset of 14 receptor types measured by in vitro autoradiography in the macaque cortex and expressed per neuron^30^ and summarized it by its first principal component (**Fig. 1a**). As in previous work relating timescales to maps of cortical microarchitecture^8,28^, this map is a normative reference obtained in other individuals. For comparison, we also considered FC, measured as the degree of each ROI (**Fig. 1a**). At the group level, INTs and RD were positively correlated (r = 0.47, p = 0.011; 29 ROIs). In contrast, degree was only weakly related to INTs at the group level (r = 0.12, p = 0.44; 45 ROIs).

Next, we fit a regression model that predicts regional INTs from RD and from each NHP’s own degree. Each variable was ranked and z-scored across the 29 ROIs with receptor data within each NHP, and the maps of the 16 NHPs were then pooled into a single model (464 observations, see **Methods**), so that one relationship was estimated for the whole group from the maps of the individual NHPs. We then partitioned the explained variance into the portions unique to each predictor and the portion shared between them. RD on its own explained 11.1% of the variance in INTs (R² = 0.111), degree on its own 14.7% (R² = 0.147), and the two together 22.3% (R² = 0.223). Of this 22.3%, 7.6% was explained only by RD, 11.2% only by degree, and 3.6% was shared between them (**Fig. 1b**). Each of these three portions was larger than expected by chance (all p < 0.001). Chance was estimated by refitting the model to 1,000 surrogate versions of each NHP’s INT map, which keep the spatial smoothness of the real map but place its values at random. Cross-validated R^2^ values were similar (leave-one-ROI-out, 0.089 for RD, 0.132 for degree, and 0.194 for both predictors). The direction of both effects was also consistent in single NHPs. When the same model was fit to each NHP separately, the regression coefficient was positive in 14 of the 16 NHPs for RD and in all 16 NHPs for degree. The INT hierarchy therefore overlapped with the hierarchy of RD, and RD and FC accounted for largely non-overlapping portions of the variance in INTs.

Given that the receptor map is the same for every NHP, it can only describe the layout that NHPs share. We therefore hypothesized that FC captures the individual component of the INT hierarchy, so that the INT map of an NHP follows its own FC and not the FC of other NHPs. As hypothesized, each NHP’s INT map was more strongly correlated with its own degree map (mean r = 0.37) than with the degree maps of other NHPs (mean r = 0.06, p < 0.001, **Fig. 1c**). Consistent with this, the variance uniquely explained by degree dropped from 0.112 to 0.005 when the degree maps were shuffled between NHPs (p < 0.001, **Fig. 1d**). This individual specificity also explains why degree and INTs were only weakly related at the group level, where individual variation is averaged out. The correlation with the NHP’s own degree map ranged from 0.24 to 0.58 in 15 NHPs but was near zero in one (r = 0.01, see **Methods**). These results show that the INT hierarchy combines a layout that is shared across NHPs and aligns with RD, and an individual component that follows each NHP’s FC.

### INTs shorten during cocaine self-administration

To assess how perturbations influence the relationship of INTs with RD and FC, we first asked how and where INTs change when the brain is perturbed. We examined three NHPs that were scanned at two drug-free baseline sessions and after 5, 45 and 95 days of cocaine self-administration (T1, T2 and T3, respectively). Because we used cocaine self-administration as a sustained perturbation of the brain to ask where INTs change, rather than how changes evolve with chronic exposure, we combined the three cocaine sessions into a single estimate of the perturbed state. For each NHP, runs with the same index were averaged across T1, T2 and T3, resulting in 18 run-level observations per ROI (three NHPs × six runs). Averaging across sessions also yields a more reliable estimate of each NHP’s INT and FC maps than any single session. INT changes were also similar across the three timepoints (see below).

We first examined whether INTs changed during cocaine self-administration. Relative to each NHP’s own baseline, INTs were significantly shorter in 21 of 48 ROIs (45 cortical and 3 striatal, median change −6.4%, false discovery rate (FDR) q < 0.05, **Fig. 2a**), and no ROI showed longer INTs. The decrease was observed in auditory (six ROIs), visual (five), default-mode (three), somatomotor (three) and multimodal integration (two) cortex, as well as in one salience and one dorsal-attention region, whereas no ROI of the reward and central-executive networks showed a significant change (**Supplementary Fig. 1a**). To exclude the possibility that this result depended on how runs were paired across sessions, we repeated the analysis for 10,000 random re-pairings of the runs, and 21 ROIs remained significant in at least 95% of them. The two drug-free baseline sessions did not differ from each other (no ROI was significant).

**Figure 2.**
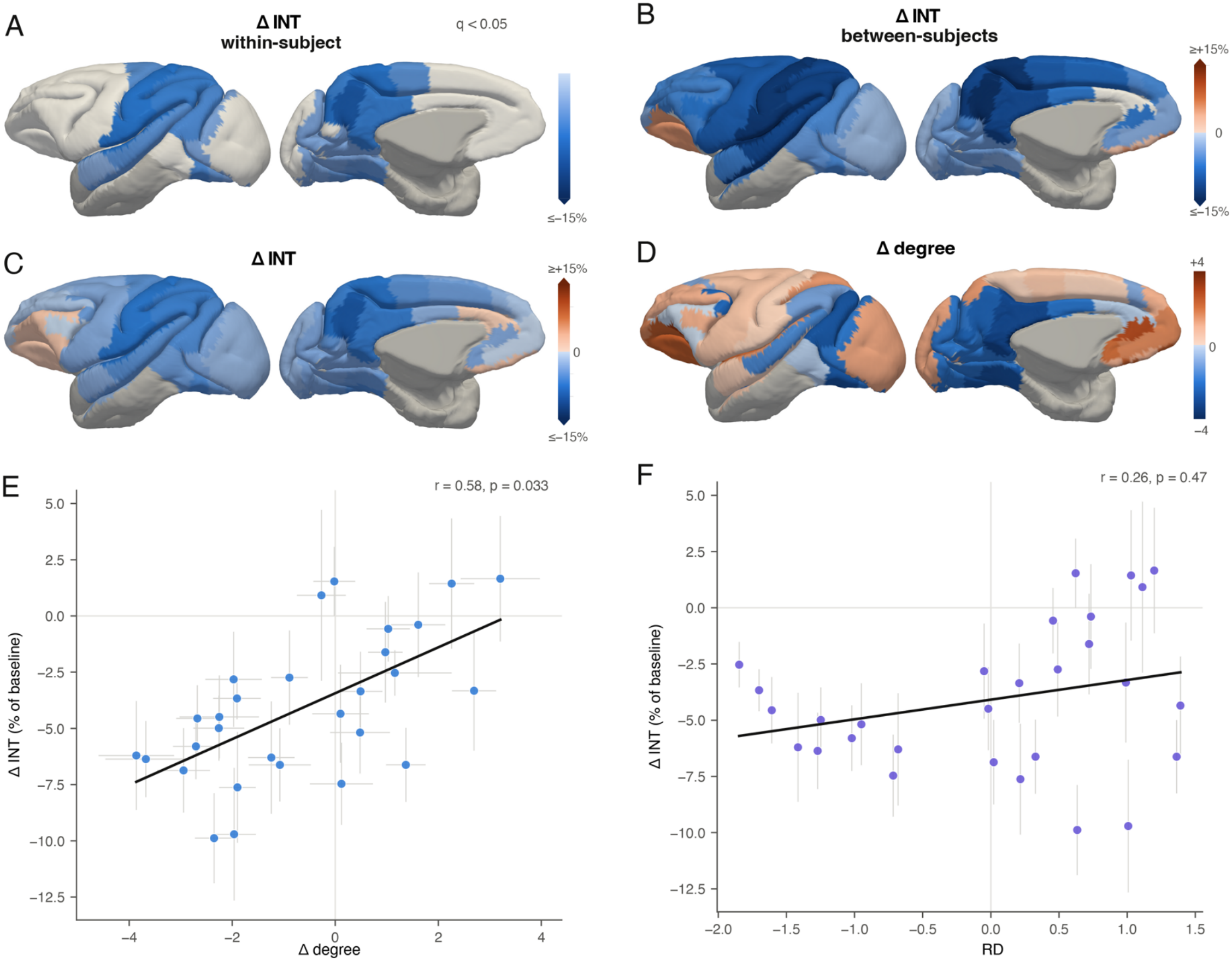
INTs shorten during cocaine self-administration, and the change tracks degree, not receptor density. **(a)** Within-subject comparison (n = 3 NHPs). Cortical ROIs with a significant decrease in INT relative to each NHP’s own baseline (FDR q < 0.05; 45 cortical and 3 striatal ROIs). Color scale: mean change in INT (% of baseline). **(b)** Between-subjects comparison (n = 3 NHPs vs. 16 naive NHPs). Cortical ROIs that differed from the naive group in at least 10% of the 560 triplets of naive NHPs. Color scale: difference from the mean of the naive NHPs (%). **(c)** Group-level map of the change in INT (Δ INT, n = 3 NHPs; 45 ROIs). Color scale: % of baseline. **(d)** Group-level map of the change in degree (Δ degree, n = 3 NHPs; 45 ROIs). Color scale: number of supra-threshold connections, cocaine minus baseline. **(e)** Δ INT follows Δ degree. Spearman r across the 29 ROIs with receptor data (r = 0.58, p = 0.033 against 10,000 spatial surrogates). Circles: ROIs (mean ± SE over runs). Black line: linear fit. **(f)** Δ INT does not follow RD. Spearman r between RD (PC1 of 14 receptor maps) and Δ INT across the same 29 ROIs (r = 0.26, p = 0.47 against 10,000 spatial surrogates). Circles: ROIs (mean ± SE over runs). Black line: linear fit.

We then examined the temporal profile of this effect. INTs were already shorter after five days and remained shorter after three months of cocaine self-administration (**Supplementary Fig. 1c**). The decrease did not change systematically over time. The course across baseline, T1, T2 and T3 was best described by a sustained shift in 33 ROIs and no change in 15, whereas a linear, quadratic, or free-means course was never preferred (**Supplementary Fig. 1d**). In addition, no ROI differed between the three timepoints in at least half of the random re-pairings of the runs (**Supplementary Fig. 1d**).

Finally, we compared the cocaine NHPs with the 16 drug-naive NHPs, using all 560 triplets of naive NHPs. In at least 10% of comparisons, INTs in the cocaine group were shorter in 41 of the 45 cortical ROIs and longer in two (median difference across the 45 cortical ROIs −7.1%, **Fig. 2b**). Thirty-four ROIs also differed from the naive mean by at least 5% (**Fig. 2b**, see **Supplementary Fig. 1b** for the difference by network).

Overall, relative to each NHP’s own baseline, INTs were therefore shorter across sensory, parietal and default-mode cortex from the first week of cocaine self-administration onwards, and the comparison with naive NHPs pointed in the same direction.

### INTs change where functional connectivity changes and are not predicted by the receptor maps

Given the shortening of INTs described above, we next asked whether RD or changes in FC predict where INTs change when the brain is perturbed. If the perturbation acts through the local receptor architecture, INT changes should differ between the levels of the receptor hierarchy. Alternatively, INTs should change where an NHP’s FC changes. At the group level, the map of INT changes resembled the map of degree changes (**Fig. 2c,d**). Posterior and medial parietal cortex demonstrated a decrease in FC and showed the largest decrease in INTs, whereas orbitofrontal and ventral prefrontal cortex demonstrated an increase in FC and changed the least. At the level of single runs, changes in INT and changes in degree were positively correlated across the 45 cortical ROIs (mean r = 0.30, t(17) = 16.57, p < 0.001, positive in all 18 runs). The correlation was also positive in each of the three NHPs (mean r = 0.38, p = 0.015 against spatial surrogates of each NHP’s map). The correlation between the two group maps had a similar size (r = 0.48). Importantly, the tests within runs and NHPs are more relevant to the hypothesis of FC predicting where INTs change than the group-level correlation. The FC-INT hypothesis concerns the individual NHP, i.e., INTs should change where the FC of the same NHP changes, and this is what the tests within runs and NHPs assess. INTs decreased in most ROIs irrespective of the direction of the change in degree. Of the 22 ROIs that gained functional connections, 19 also showed shorter INTs (mean change −3.3%, compared to −5.2% in the 23 ROIs that lost functional connections). Changes in degree were therefore related to the size of the decrease in INTs, not to whether it occurred. Most of the change was in fact a decrease shared by all ROIs. The average change of each run across ROIs accounted for 63% of the total change in INTs, whereas differences between ROIs that were consistent across runs accounted for only 8%.

To compare degree and RD on the same ROIs, we restricted the analysis to the 29 ROIs with receptor data. INTs changed to a similar extent in these ROIs and in the 16 cortical ROIs without receptor data (mean −4.1% and −4.6%, respectively). As hypothesized, changes in degree were correlated with changes in INTs on these ROIs. At the level of single runs, the correlation was positive (mean r = 0.29, t(17) = 5.68, p < 0.001, **Supplementary Fig. 2a**), and it was significant in all of 10,000 random re-pairings of the runs. The correlation between the two group maps was also significant (r = 0.58, p = 0.033 against spatial surrogates, **Fig. 2e**).

The coupling between changes in INT and degree was present at each timepoint (see **Supplementary Fig. 2b,c**). Because INTs and degree were estimated from the same runs, noise shared within a run could produce such a coupling. We therefore split the six runs of each session into two halves and computed the change in INT from one half and the change in degree from the other (2,000 random splits). The correlation across ROIs was nearly as strong as when both changes came from the same half (mean r = 0.24 versus 0.28 over the nine NHP-by-timepoint maps), so the coupling is not explained by noise shared within runs.

In contrast, on the same 29 ROIs, RD was not significantly correlated with INT changes at the level of single runs (see **Supplementary Fig. 2a**) or between the group maps (r = 0.26, p = 0.47 against spatial surrogates, **Fig. 2f**). None of the 14 individual receptor maps was correlated with INT changes either (all p ≥ 0.28 against spatial surrogates), and the same held when each receptor map was correlated with the nine maps of INT changes, one per NHP and timepoint (see **Supplementary Fig. 2d**). Hence, the normative receptor map did not predict where INTs changed.

## Discussion

Neural timescales in macaque cortex combine two components with more than one source. A layout that is shared across NHPs aligned with RD, and an individual component followed each NHP’s own FC. RD and FC accordingly explained distinct portions of the variance in INTs. When the brain was perturbed by chronic cocaine use, INTs were shorter in most regions, and regional differences in the size of this decrease tracked changes in each NHP’s FC rather than the normative receptor map. FC thus tracked both what differs between individuals and where INTs changed.

Our data support previous findings that INTs and FC are coupled^9,12,19^ and show that this coupling is specific to each individual. Each NHP’s INT map followed its own FC map and not those of other NHPs. In the joint model, degree accounted for more unique variance in INTs than RD, and this contribution all but disappeared when degree maps were exchanged between NHPs. Once averaged across NHPs, degree was only weakly related to INTs, unlike the gradients of FC^12^. In humans, group-average FC degree was likewise not robustly related to blood-oxygen-level-dependent (BOLD) timescales^41^. Gradients capture the dominant axes of FC that NHPs share, whereas regional degree appears to be largely individual. Analyses of group-average maps can therefore miss a contribution of FC that is present in every individual.

The coupling between INTs and FC extended from differences between individuals to change within individuals. During cocaine self-administration, changes in INTs tracked changes in FC, consistently within each NHP and at each timepoint. To our knowledge, this is the first study to follow timescales and FC within the same individuals over months of drug self-administration. Timescales are known to change with attention, task demands and behavioral context^8,20,21^, and our results suggest that such changes may accompany changes in FC. A coupling of the two changes is consistent with large-scale models of the cortex, in which the timescale of an area reflects both local recurrent excitation and the input that the area receives from the rest of the network^16,42^. Removing long-range input in such models shortens timescales, particularly in association areas, and compresses the overall hierarchy^16^. A reduction in the input a region receives (lower degree) could therefore shorten its timescale, in line with the coupling that we observed between decreases in degree and in INTs.

Earlier evidence linking receptors to timescales was indirect, coming from gene expression and from PET maps compared across different sets of individuals^8,27,28^. Here, we used receptor densities measured by quantitative autoradiography in macaques, which, to our knowledge, had not previously been compared with timescales. Treating these maps as a normative reference and pairing them with FC measured in each NHP allowed us to separate what NHPs share from what is individual. The alignment of the shared INT component with RD agrees with models in which a gradient of synaptic excitation along the cortical hierarchy contributes to the hierarchy of timescales without being sufficient on its own^16,17^. The densities of the 14 receptor types covaried strongly across regions, with a single component explaining most of their variance, so our data cannot attribute this alignment to particular receptors such as NMDA or D1^25,26^.

The alignment between INTs and RD, in contrast, did not extend from the shared layout to change within individuals. During cocaine self-administration, neither RD nor any of the single receptor maps, including those of NMDA and D1 receptors, was correlated with the size of the decrease in INTs. This was unexpected, because cocaine’s effects are mediated by monoamine receptors, and drugs acting on these systems alter the temporal autocorrelation of fMRI signals in humans^43,44^. One explanation is that our tests concern the regional pattern of the change, and most of the change was not regional. Most of it was a decrease shared by all regions, and only a small part was a consistent regional pattern. A shift that is shared by all regions has no regional pattern for a receptor map to predict. A change in neuromodulatory tone could produce such a shift. Raising catecholamine levels alters cortical dynamics and inter-regional correlations over large parts of the cortex^45,46^. These effects are not uniform and do not by themselves predict a shortening, but they show that monoamine levels can alter dynamics over much of the cortex. The molecular action of cocaine may therefore be expressed in the global shift, with the regional pattern on top of it following FC. In addition, many of cocaine’s primary targets lie in subcortical structures that the receptor maps do not cover. The timing points the same way. INTs were already shorter after five days, whereas striatal D1 and D2 receptor densities change only with extended exposure^37^. The early change in INTs is thus unlikely to reflect a change in RD, although receptor remodeling may shape INTs at later stages.

As in previous studies that related timescales to normative maps of myelination, gene expression or RD^8,22,27,28^, our receptor map came from an independent dataset and was the same for every NHP. This design has two advantages. The alignment between INTs and RD holds across datasets obtained in different NHPs with different methods, which suggests that it is a general feature of macaque cortex and not a property of one cohort. A common receptor reference is also what allowed FC, measured in each NHP, to isolate the individual component. The same design limits what can be concluded about receptors, because receptor densities are not identical across individuals. In the human cortex, the variability of several receptors across individuals approaches or exceeds their variability across regions^47^, and receptor availability depends on age, sex, smoking, and genetic and environmental factors^48,49^. In macaques, dopamine D2 receptor availability differs with social rank^50^, predicts future rates of cocaine self-administration and decreases during it^51^. Our results therefore show that a normative receptor map does not account for individual variation or change in INTs, not that receptors play no role in them. Testing this will require receptor measurements in the same NHPs.

These findings are relevant to the pathophysiology of substance use disorders. INTs were shorter across sensory, parietal and default-mode cortex, outside the classical reward circuit, in agreement with metabolic mapping of chronic cocaine self-administration in rhesus macaques^52,53^. Because INTs are thought to reflect the window over which a region integrates information^1,5^, shorter INTs would be expected to reduce the integration of information over time. Whether this relates to the cognitive and behavioral changes that accompany chronic drug use remains to be tested. Cross-sectional studies in humans mostly report the opposite direction, with longer INTs in sensory and default-mode networks in cocaine use disorder^54^, and longer INTs in the thalamus but shorter INTs in visual cortex in alcohol use disorder^55^. Such studies cannot separate the effect of the drug from differences that precede it, and they examined individuals after years of use and at various stages of abstinence. Here, each NHP served as its own drug-free baseline and was scanned during active self-administration. INTs shortened within the first week and stayed shorter over three months, which suggests that altered INTs can arise from drug exposure itself, early in its course. The difference in direction from the human studies may therefore reflect the stage at which INTs are measured.

The organization of INTs in macaque cortex thus combines a layout shared across NHPs that aligns with RD and an individual component that follows each NHP’s own FC. Under a sustained perturbation, INTs shifted globally and, at the regional level, changed where FC changed. We do not see receptor architecture and FC as alternatives. RD may set the stable layout, whereas FC tracks what differs between individuals and what changes over time.

## Methods

All procedures were carried out in accordance with the University of Minnesota Institutional Animal Care and Use Committee and the National Institutes of Health standards for the care and use of nonhuman primates. NHPs were fed ad libitum, had free access to water, and were housed in a light- and temperature-controlled colony room.

## Subjects

### Drug-naive group

Resting-state fMRI data were acquired in single sessions (5–6 runs each) and used in our final analyses from 16 naive macaques (10 *Macaca mulatta*, 6 *Macaca fascicularis*, 7 female, ages 3-10 years, weights 4-14 kg).

### Longitudinal cocaine self-administration group

Three macaques without prior drug exposure (2 female *M. fascicularis* and 1 male *M. mulatta*, ages 4–6 years, weights 4–8 kg) took part in a longitudinal cocaine self-administration study^40^ and were included in the present study as the longitudinal group.

## Cocaine self-administration

### Surgery

Each NHP in the longitudinal group was implanted with a vascular access port (Access Technologies) connected to an intravenous catheter in the saphenous vein. The port was accessed with a non-coring right-angle Huber needle after disinfection of the skin with 2% chlorhexidine. During self-administration periods, the port was flushed with saline and locked daily with taurolidine-citrate solution or alteplase. Outside of self-administration periods the port was flushed and locked with alteplase monthly.

### Self-administration protocol

NHPs were seated in a primate chair facing a response lever and lights signaling drug availability (red) and delivery (yellow). After training with juice reinforcement, NHPs self-administered cocaine under an intermittent-access protocol: six cycles of 5 minutes of drug availability (or until 20 lever presses) followed by 25 minutes of unavailability. Each lever press during availability produced one infusion. Sessions were 5 days per week on average with a duration of 150–180 minutes.

### Cocaine delivery

Cocaine hydrochloride (10 mg/ml in 0.9% saline, doses based on freebase weight) was infused intravenously at 0.075 mg/kg per infusion (6.46 ml/min, 300–600 ms per infusion), with a maximum of 9 mg/kg per session.

### MRI scan timing

Resting-state fMRI was acquired at two drug-free baseline sessions at least 90 days apart (T01, T02) and after 5, 45 and 95 days of cocaine self-administration (T1, T2, T3). Each scan included six runs. All scans were performed after 2 days without cocaine, to avoid acute drug effects and early abstinence effects.

## MRI acquisition

### Anesthesia

Anesthesia was induced with ketamine (10 mg/kg, IM) and dexmedetomidine (13 µg/kg, IM) and maintained with 1–2% isoflurane in oxygen and a constant-rate infusion of dexmedetomidine (4.5 µg/kg/h). Isoflurane was lowered to 1% for functional imaging. Anesthetic state was assessed across scans using physiological monitoring of temperature, respiration rate, end-tidal CO_2_, SpO_2_, and heart rate at regular intervals throughout each scan^40^.

### Acquisition

Data were collected on a passively shielded 10.5 T, 88-cm bore magnet (Magnetom 10.5 T Plus, Siemens, ‘SC72’ body gradients, slew rate 200 mT/m/s and 70 mT/m maximal strength) with a custom coil combining an 8-channel transmit/receive dipole array with 24 receive loops (32 receive channels)^56^. NHPs were scanned in sphinx position using a coil holder designed for semi-stereotaxic positioning. After B0 shimming and B1+ calibration, T1-weighted MP-RAGE images (0.5 mm isotropic, TR = 3300 ms, TE = 3.56 ms, TI = 1140 ms, flip angle = 5°, GRAPPA = 2, 3–5 averages) and a matched T2-weighted turbo spin-echo image were acquired. Functional data were acquired with 2D multiband gradient-echo EPI (TR = 1110 ms, TE = 17.6 ms, flip angle = 60°, 58 slices, 0.75 mm isotropic, matrix 108 x 154, FOV 81 x 115.5 mm^2^, GRAPPA = 3, multiband factor = 2, partial Fourier = 7/8, left-right phase encoding), with 700 volumes per run (12.95 min). Five volumes with reversed phase encoding were acquired for distortion correction. Further details are given in Manea et al.^12^.

## MRI preprocessing

### Preprocessing pipeline

Images were denoised using NOise Reduction with DIstribution Corrected (NORDIC) PCA^57,58^, motion-corrected with MCFLIRT (registration to the first volume)^59^, slice-time corrected, and corrected for EPI distortion with topup^60,61^. Anatomical images were nonlinearly registered to the NIMH Macaque Template (NMT v2)^62,63^ with ANTs^64^ and AFNI 3dQwarp^65^. Distortion correction, motion correction and normalization were applied in a single sinc interpolation. Images were spatially smoothed (2 mm FWHM), linearly detrended, and denoised by linear regression of five principal components of masked white matter and cerebrospinal fluid, followed by band-pass filtering (0.008–0.09 Hz). Data were analyzed in NMT v2 space^62^ on a 0.75-mm grid and both groups were processed with the same pipeline.

### Atlases

Cortical voxels were labeled with the Cortical Hierarchy Atlas of the Rhesus Macaque (CHARM)^63^ and subcortical voxels with the Subcortical Atlas of the Rhesus Macaque (SARM)^66^. Analyses were carried out on CHARM level-4 ROIs.

### Regions

All analyses included ROIs from a collection of 45 CHARM level-4 cortical ROIs. The analyses of the change in INT (**Fig. 2** and **Supplementary Fig. 1**) additionally included three striatal areas from SARM level 5: caudate, putamen and nucleus accumbens. Regional INT was the mean over the valid voxels of the ROI, computed per run. ROIs are bilateral. Nine CHARM level-4 ROIs were excluded from all analyses because of low temporal signal-to-noise ratios (tSNR, temporal mean divided by standard deviation of the preprocessed signal) or missing connectivity data in the naive group (see **Excluded regions** for specific ROIs).

## Intrinsic neural timescales (INTs)

INTs were estimated for each voxel and run from the autocorrelation function (ACF) of the preprocessed BOLD time series, as in Manea et al.^12^ (see also Watanabe et al.^7^). INT was defined as the sum of the ACF values in the initial positive period. Voxels with an INT of zero in a run were excluded for that run. Regional INT was computed over voxels valid in every run of the three NHPs for the longitudinal analyses (81,192 cortical voxels), over voxels valid in all 19 NHPs for comparisons with the naive group, and over the valid voxels of each run for analyses within the naive group.

## Functional connectivity (FC)

FC was computed with the CONN toolbox^67^ as Fisher-transformed bivariate correlations between the mean BOLD time series of CHARM level-4 ROIs^40^. Connectivity matrices were thresholded at a fixed cost of 0.15 (retaining the strongest 15% of connections), and the degree of each region was defined as the number of its supra-threshold connections^68^. For the longitudinal NHPs (CONN v24), the network comprised 57 ROIs and degree was computed for every run. For the naive NHPs (CONN 22.a), the network comprised 49 cortical ROIs (OFa-p, OLF, cl_OFC, ERh and PRh were not included), and one degree map per NHP was computed from its subject-level connectivity matrix across all runs. In both cases, degree was analyzed in the 45 cortical ROIs included in the INT analyses.

## Receptor density maps

Receptor densities for 14 receptor types (AMPA, kainate, NMDA, GABA-A, GABA-A/BZ, GABA-B, M1, M2, M3, α1, α2, 5-HT1A, 5-HT2A, D1) were taken from Froudist-Walsh et al.^30^, who measured them by in vitro receptor autoradiography in 109 cortical areas of three male *M. fascicularis* and expressed them per neuron using the neuron densities of Collins et al.^69^. The maps, defined on the Yerkes19 surface^70^, were warped to NMT v2 with AFNI (3dNwarpApply, nearest-neighbor interpolation)^65^ and resampled to the analysis grid. They cover one hemisphere and, as in the original data, do not include temporal, auditory or insular cortex. The 29 level-4 ROIs in which at least 50% of the left-hemisphere voxels carried receptor data were used. Regional values were the mean over those voxels. The 14 regional maps were z-scored across the 29 ROIs and principal component analysis was performed. The first component explained 91% of the variance, loaded positively on all 14 receptors and correlated with the summed density of all receptors. It is referred to as RD.

## Statistical approach

### Spatial null models

Where stated, correlations between maps were tested against surrogate maps that preserve the spatial autocorrelation of the data, generated by variogram matching with BrainSMASH^71^. Distances were Euclidean distances in mm between the centroids of the ROIs in the left hemisphere. Unless stated otherwise, surrogates were generated for the map of INT or of the change in INT. The observed statistic was compared with its distribution over surrogates, and the two-sided p value was (1 + number of surrogates with |statistic| ≥ |observed|) / (1 + number of surrogates). For terms of explained variance (R^2^), p was the share of surrogates with a value at least as large as the observed one (one-sided).

### Statistics and software

Tests were two-sided unless stated otherwise. Multiple comparisons were corrected with the Benjamini–Hochberg false discovery rate^72^ where stated. Correlations across ROIs are Spearman rank correlations. In the longitudinal analyses, runs were treated as observations (18 per comparison: three NHPs × six runs) following Manea et al.^40^ to use the large amount of data acquired per NHP and account for variability within sessions. Analyses were run in Python 3.10.12 with NumPy 2.2.6^73^, SciPy 1.15.3^74^ and Matplotlib 3.10.9^75^. Spatial nulls used BrainSMASH 0.11.0^71^ and surface rendering PyVista 0.49.1^76^.

## Drug-naive analyses

### Shared hierarchy

Regional INT per NHP was the mean over runs (5–6 per session). The 16 NHPs were split at random into two halves (1,000 splits), the regional INT profiles of each half were averaged, and the two profiles were correlated across the 45 ROIs (Spearman). For the comparison with RD (29 ROIs), the group INT map was the mean of the 16 NHPs’ rank-z maps. For the comparison with degree (45 ROIs), the group INT map and the group degree map were the mean of the 16 NHPs’ maps. Both group-level correlations are reported with the uncorrected p value of the Spearman correlation.

### Own versus other NHPs’ maps

For each naive NHP, the INT map was correlated (Spearman, 45 ROIs) with its own degree map and with the degree maps of the other 15 NHPs. The difference was tested by shuffling the pairing between INT maps and degree maps across NHPs 10,000 times. In one naive NHP, the INT map was not correlated with its own degree map (r = 0.01). This was not due to a single run, as the correlation was close to zero in each of its six runs (r between −0.09 and 0.10). In a model fit to this NHP alone, RD explained 48% of the variance in INTs and degree 3%.

### Joint model

In the 29 ROIs with receptor data, INT was regressed on RD and the NHP’s own degree by ordinary least squares. All three variables were ranked and z-scored within NHP, and the 16 NHPs were stacked with shared coefficients (464 observations). The variance explained by RD alone, by degree alone, and by both was partitioned into the part unique to RD (R² of both minus R² of degree), the part unique to degree and the shared part. Each term was tested against 1,000 spatial surrogates generated independently for each NHP’s INT map and passed through the same pipeline. Predictive accuracy was estimated by leave-one-ROI-out cross-validation, with the held-out ROI removed from every NHP. The model was also fit for each NHP separately. Finally, the variance unique to degree with the correct pairing was compared with 2,000 shuffles of the degree maps between NHPs (one-sided).

## Longitudinal analyses

### Combined cocaine sessions (Perturbed state)

The longitudinal analyses asked whether INTs change where functional connectivity changes under a sustained perturbation, and not how the change evolves with chronic exposure. For the main analyses the three cocaine sessions were therefore combined into one estimate of the perturbed state. For each NHP and run index *r* = 1…6, the cocaine value of an ROI was the mean of its value in run *r* of T1, T2 and T3. This was done for regional INT and, in the same way, for degree. It gives 18 values per ROI (3 NHPs × 6 run indices), the same number of units as in the analyses by timepoint. Tests of the course over time showed that the change in INT did not differ between T1, T2 and T3. Because the assignment of run indices across sessions is arbitrary, all tests were repeated for random re-pairings of the runs (see below).

### Change in INT relative to the NHPs’ own baseline

For each NHP, ROI and run index *r*, the baseline value was the mean of the regional INT of run *r* of T01 and run *r* of T02, and the change was 100 × (cocaine value / baseline value − 1), with the cocaine value combined over T1–T3 or taken from a single timepoint. For each of the 48 ROIs, the 18 changes were tested against zero with a two-sided one-sample t test (df = 17), and p values were corrected with the Benjamini–Hochberg false discovery rate (FDR)^72^ over the 48 ROIs. For the analysis by timepoint, the correction was over 144 tests (48 ROIs × 3 timepoints). The same test was applied to the two baselines (100 × (T02 run / T01 run − 1), FDR over 48 tests) to serve as a control. The test was repeated for 10,000 random re-orderings of the runs within each NHP (the run order of T01, T02, T2 and T3 permuted independently, T1 fixed). For the analyses by timepoint, only the baseline runs were re-ordered. To separate a change shared by all ROIs from a regional pattern, the matrix of changes (45 cortical ROIs × 18 runs) was partitioned into the mean of each run across ROIs (global shift), the mean of each ROI across runs after removal of the run means (regional pattern shared by runs), and the remainder. Each part is reported as its share of the total sum of squares of the change about zero.

Whether the three timepoints differ was tested per ROI with Hotelling’s T²^77^ on the two within-run differences (T2 − T1, T3 − T2, F(2,16), FDR over 48 ROIs). In addition, five models of the trajectory from baseline were compared per ROI with the Bayesian information criterion^78^. These were no change, a sustained shift (the same change at T1, T2 and T3), linear, quadratic and free means, with time coded in days (5, 45, 95). All tests were repeated for 10,000 random re-pairings of the runs.

### Change in INT relative to naive group

Regional INT per run was computed for the three longitudinal NHPs (baseline: run-wise mean of T01 and T02, cocaine: combined over T1–T3) and for the 16 naive NHPs, using the voxels valid in every run of all 19 NHPs. To compare groups of equal size, the 18 values of the cocaine NHPs were compared with the 15–18 runs of every one of the 560 possible triplets of naive NHPs (Welch’s t test, two-sided, runs as units)^79^, with FDR correction within each triplet over 96 tests (48 ROIs × baseline and cocaine). For each ROI we report the share of the 560 triplets in which it is significant in one direction, and the size of the difference, 100 × (mean of the three cocaine NHPs / mean of the 16 naive NHPs − 1).

### Receptor density, change in degree, and change in INT

For a combined cocaine run paired with one T01 run and one T02 run of the same NHP, the change in INT was the percentage change relative to the mean of the two baseline runs. The change in degree was the degree of the cocaine run minus the mean degree of the two baseline runs. Because the choice of baseline runs is arbitrary, each cocaine run was paired with all 36 combinations of a T01 and a T02 run of the same NHP, and its change maps were averaged over the 36 pairings. Group maps were the mean over the 18 runs (45 ROIs).

On the 29 ROIs with receptor data, the group map of the change in INT was correlated (Spearman) with the group map of the change in degree and with RD. Both correlations were tested against the same 10,000 spatial surrogates of the map of the change in INT (two-sided). For each of the 18 combined runs, the map of its change in INT was correlated across the 29 ROIs with the map of its own change in degree and with RD. The Fisher-z-transformed correlations were averaged over the run’s 36 baseline pairings and tested against zero with a one-sample t-test over runs (df = 17). The same run-level test was computed across all 45 ROIs for the change in degree. In addition, for each NHP, the map of the change in INT (mean over its six combined runs) was correlated with the map of its own change in degree across the 45 ROIs, and the mean r over the three NHPs was tested against the same mean in 10,000 spatial surrogates of each NHP’s map. In 10,000 single random re-pairings of the runs (run order of T01, T02, T2 and T3 permuted within NHP), the test was significant in 100% of re-pairings for degree and in none for RD.

Each of the 14 receptor maps was correlated with the group map of the change in INT and tested against the same spatial surrogates, with FDR correction over the 14 maps. The correlation between the change in INT and the change in degree was also computed for T1, T2 and T3 separately (18 runs per timepoint, all 36 baseline pairings, 45 ROIs). The group-level correlations at each timepoint (**Supplementary Fig. 2c**) are reported with uncorrected p values. For the receptor maps, the nine maps of the change in INT (three NHPs × three timepoints, 29 ROIs) were correlated with each receptor map and the mean r was tested against 1,000 surrogates of each map. To exclude the possibility that the coupling arises because INT and degree are measured in the same runs, the six runs of each session were split at random into two halves (2,000 splits) and the change in INT from one half was correlated with the change in degree from the other half and compared with the correlation when both came from the same half.

### Networks

For summaries, regions were grouped into nine networks. Each CHARM level-4 ROI was assigned to the network of the majority of its level-6 parcels, and the three striatal areas were counted in the reward network. The networks were reward (RN: areas 32, 25, 10, 14, 11/13, 12m/o, plus caudate, putamen and nucleus accumbens), salience (SAL: area 24, area 7 in the inferior parietal lobule, insula/Pi), default mode (DMN: 7m, PCC, RSC), central executive (CEN: 8B, rostral dlPFC, rostral and caudal vlPFC), dorsal attention (DAN: 8A, lateral and ventromedial IPS), somatomotor (SMN: M1, PM, SMA/preSMA, MCC, SI, SII, area 5, Ri), multimodal integration (MIN: STSf, STSd, TE in STSv), auditory (AUD: core, medial and lateral belt, RTp, STGr, STGc) and visual (VIS: V1–V4, V6, V6A, MT, MST, TEO).

### Excluded regions

Nine CHARM level-4 ROIs were excluded: parahippocampal cortex (paraHipp), gyral TE, dorsal temporal pole (TGg/TGd), anterior temporal pole (TGa), perirhinal (PRh) and entorhinal (ERh) cortex, olfactory cortex (OLF), OFa-p and cl_OFC. Temporal-pole, parahippocampal, gyral-TE, perirhinal, entorhinal and olfactory ROIs had low tSNR. PRh, ERh, OLF, OFa-p and cl_OFC are absent from the connectivity data of the naive NHPs, so excluding them ensured all analyses involved the same ROIs. All permutation and surrogate nulls were computed on the reduced set of ROIs.

**Supplementary Figure 1.**
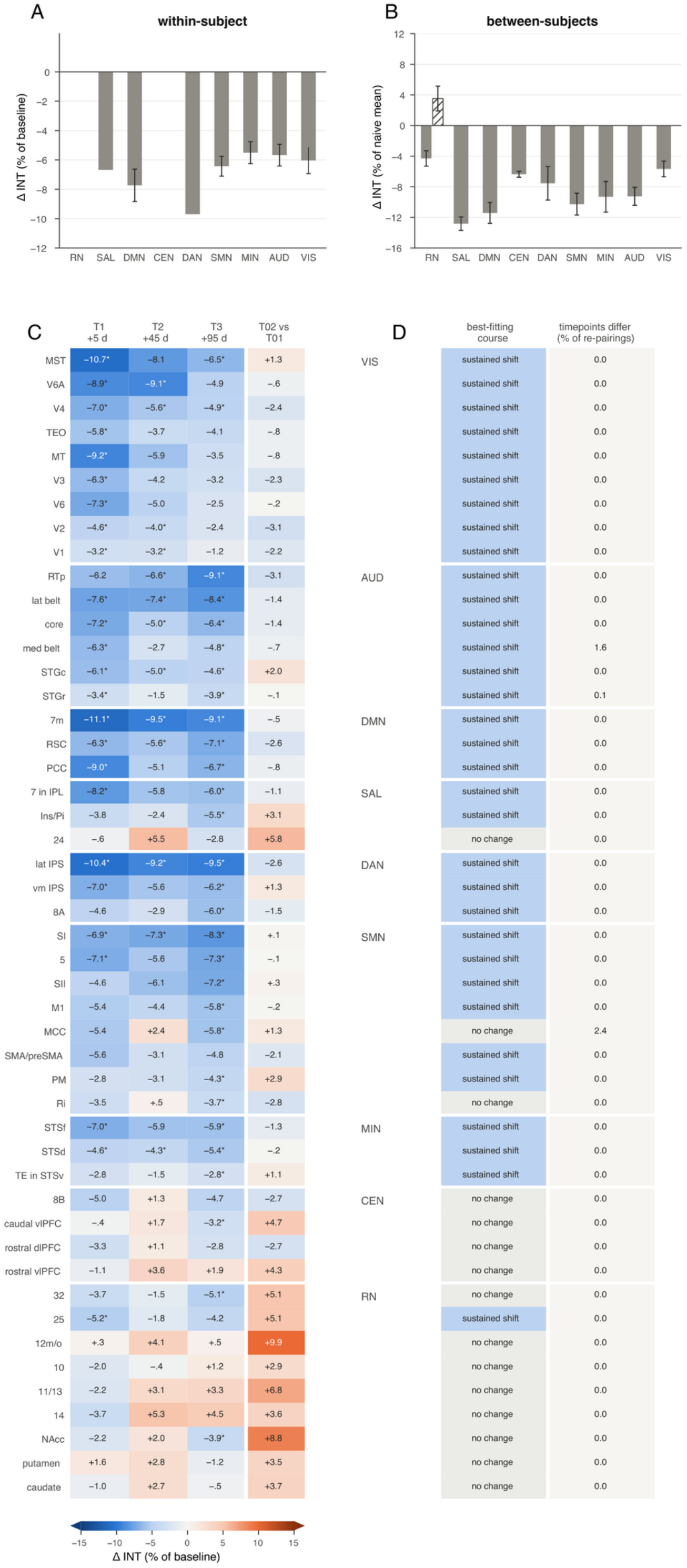
Changes in INT by network, by ROI and over time during cocaine self-administration. **(a)** Within-subject comparison by network (n = 3 NHPs; 48 ROIs). Mean change in INT of the ROIs with a significant decrease relative to each NHP’s own baseline (FDR q < 0.05). Bars: mean ± SE across ROIs. **(b)** Between-subjects comparison by network (n = 3 NHPs vs. 16 naive NHPs; 48 ROIs). Mean difference from the naive mean of the ROIs that differed from the naive group in at least 10% of the 560 triplets of naive NHPs. Solid bars: shorter INTs. Hatched bars: longer INTs. **(c)** Change in INT for each ROI at T1, T2 and T3 and for the drug-free control (T02 vs. T01) (n = 3 NHPs; 18 runs; 48 ROIs, grouped by network). Color scale: mean change in INT (% of baseline). * FDR q < 0.05 (144 tests, baseline 48 tests). INTs decreased significantly in 25, 13 and 29 of the 48 ROIs at T1, T2 and T3. No ROI was significant between T01 and T02. **(d)** Course over time for the same ROIs. Left: best-fitting course across baseline, T1, T2 and T3 (Bayesian information criterion), which was a sustained shift (the same change at T1, T2 and T3) in 33 ROIs and no change in 15 ROIs. Right: percentage of 10,000 random re-pairings of the runs in which the three timepoints differed (Hotelling’s T², FDR q < 0.05 over 48 ROIs, maximum 2.4%). RN, reward network. SAL, salience. DMN, default mode. CEN, central executive. DAN, dorsal attention. SMN, somatomotor. MIN, multimodal integration. AUD, auditory. VIS, visual.

**Supplementary Figure 2.**
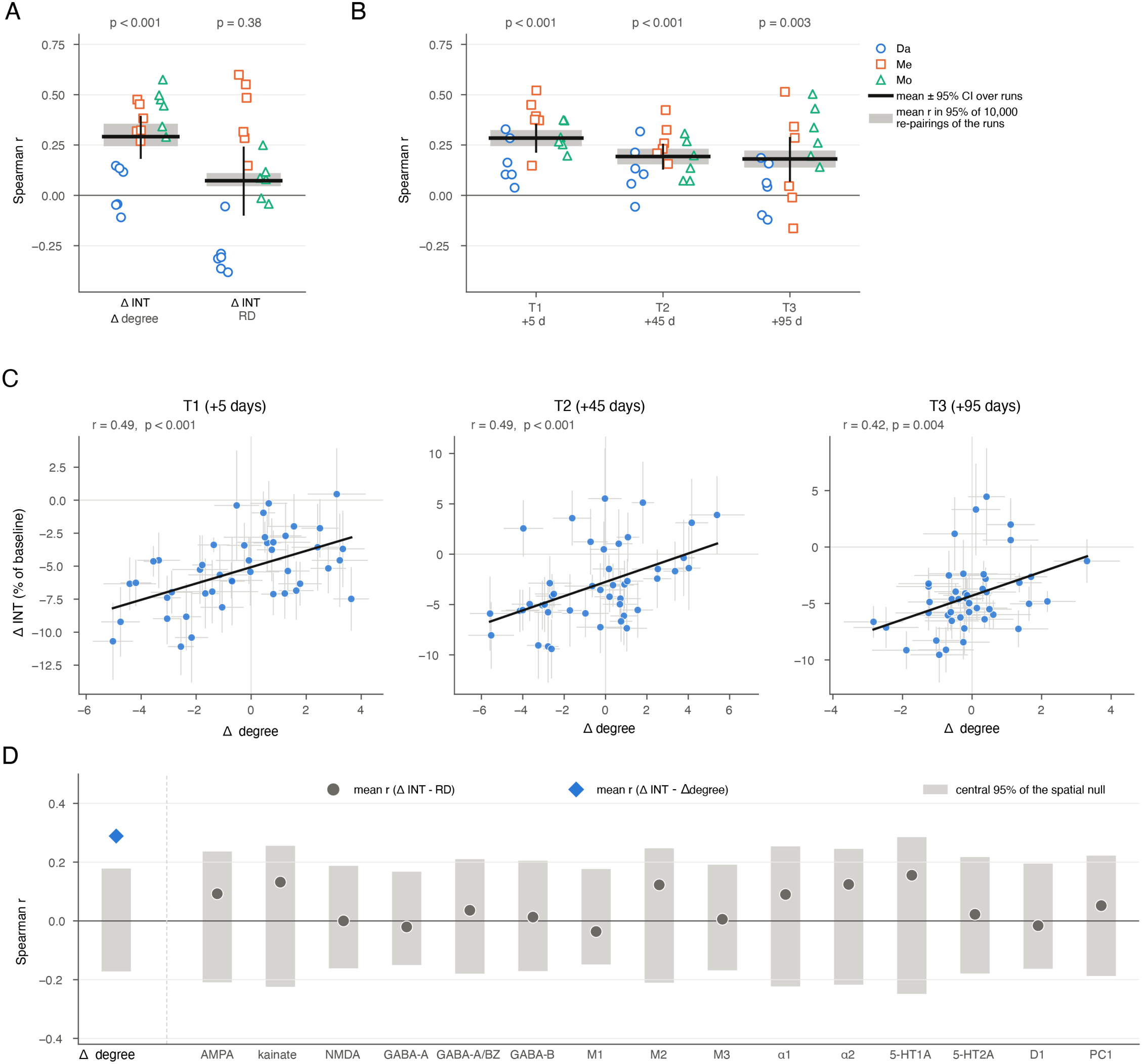
Δ INT follows Δ degree in single runs and at each timepoint, and no receptor map is related to it. **(a)** Runs as subjects, cocaine sessions combined (n = 3 NHPs; 18 runs; 29 ROIs). Spearman r across ROIs between each run’s Δ INT and its own Δ degree (left, mean r = 0.29, t(17) = 5.68, p < 0.001) or RD (right, mean r = 0.07, t(17) = 0.91, p = 0.38). **(b)** Runs as subjects at T1, T2 and T3 (n = 3 NHPs; 18 runs; 45 ROIs). Spearman r across ROIs between each run’s Δ INT and Δ degree (mean r = 0.28, 0.19 and 0.18, p < 0.001, p < 0.001 and p = 0.003, one-sample t test over runs). Symbols: runs, one shape per NHP. Black line: mean ± 95% CI over runs. Grey band: mean r in 95% of 10,000 random re-pairings of the runs. **(c)** Group-level relationship between Δ INT and Δ degree at T1, T2 and T3 (n = 3 NHPs; 45 ROIs). Spearman r across ROIs. Circles: ROIs (mean ± SE over 18 runs). Black line: linear fit. **(d)** No receptor map is related to Δ INT. Mean Spearman r between each of the 14 receptor maps or PC1 and the nine Δ INT maps (3 NHPs × 3 timepoints; 29 ROIs), all p ≥ 0.28. Grey circles: receptor maps. Blue diamond: Δ degree on the same ROIs. Grey bars: central 95% of the spatial null (1,000 surrogates of each map).

## Author contributions

Tait Erickson: Data Collection, Writing—original draft, Writing—review and editing. Cyrus Ghane: Data analysis, Writing—review and editing. Jan Zimmermann: Conceptualization, Data curation, Formal analysis, Funding acquisition, Investigation, Methodology, Resources, Software, Supervision, Writing—original draft, Writing—review and editing. Ana M.G. Manea: Conceptualization, Data Collection, Data Curation, Formal analysis, Investigation, Methodology, Software, Visualization, Writing—original draft, Writing—review and editing, Funding acquisition.

## Ethics approval and consent to participate

All experimental procedures were approved by the University of Minnesota Institutional Animal Care and Use Committee and were performed in accordance with relevant guidelines and regulations, including the National Institutes of Health standards for the care and use of non-human primates. No human participants were involved in this study, so consent to participate is not applicable.

